# A multi-temporal view of tick habitat suitability across Arkansas

**DOI:** 10.64898/2026.12.21.775931

**Authors:** Dalton W. Williams, Brad G. Peter, Ashley Dowling

## Abstract

Ticks in Arkansas are significant public health and veterinary hazards, though analysis of the spatiotemporal suitability of ticks in Arkansas has historically only been conducted at coarsely aggregated spatial and temporal scales. This research maps numerous temporal aggregations of species distribution models at a 250 m spatial resolution to elucidate variations in suitability over fine timescales. The Modifiable Temporal Unit Problem (MTUP) is of specific interest in this letter, as temporal aggregation selections come with a degree of bias, which this paper aims to overcome by presenting a multi-temporal view. Over the two study epochs, various aggregations of months lend to vastly different ecological and public health implications as niche expands and contracts seasonally.

## 1 Introduction

### 1.1 Ticks in the Arkansan Context

Arkansas is notable for its high incidences of rickettsial infections transmitted by ticks (ADH, 2024; Frank & Dowling, 2019). The Arkansan landscape is vastly suitable for ticks, as it is primarily composed of forests, some grasslands, and sparsely populated rural areas (Dewitz, 2023; HRSA, 2021), providing easy passage for host species like deer, mice, and racoons to transport ticks into close proximity with humans and domestic animals (Kilpatrick et al., 2014). There are several endemic species in Arkansas that exhibit variations in their realized ecological niche, which is related to preferred hosts and questing behaviors (Leal et al., 2020; Ma et al., 2021, Williams et al., *Preprint*). Despite exhibiting advantageous environmental conditions, and recent sampling of the “Blacklegged Tick” (*I. scapularis*), cases of Lyme disease (*Borrelia* genus) are remarkably low, accounting for ∼20 cases on average per year, as compared to Spotted Fever Rickettsiosis (SFR; *R. rickettsii*), which ranges between several hundred to 1,200 cases per year (ADH, 2025; Frank & Dowling, 2019). SFR is the most prevalent tick-borne disease (TBD) in Arkansas and is notable for inflicting serious morbidity and mortality in clinical infections (CDC, 2025).

Arkansas is considered a rural state, with over 44% of the population living in areas defined by the U.S. Census Bureau as rural, compared to the national average of 19% (HRSA, 2021).

Arkansas ranks 48^th^ nationally in the Center for Disease Control and Prevention’s (CDC) Social Vulnerability Index (SVI), indicating the importance of illuminating the multi-temporal nature and expansion of TBD risk across time and space in this highly vulnerable state (CDC, 2024). Evaluating the expanding fundamental ecological niche in a temporally comprehensive manner uncovers the dynamic variations in habitat suitability that may otherwise be missed by coarser temporal aggregations.

### 1.2 Prior Ecological Niche and Species Distribution Modeling

This letter expands on a model developed by Williams et al. (*Preprint*) that mapped tick species distributions across the critical temporal period of June and July, when biophysical suitability is high and ticks are active. The species distribution model (SDM) was constructed using the Random Forest machine learning classifier and was trained on a suite of remote sensing-based climate and land data at tick sample locations (Dowling et al., 2022); parameterization and validation is fully discussed in Williams et al. (*Preprint*). The products presented here go beyond the peak suitability period to provide a fine-scale, temporally continuous view of tick presence probability in Arkansas. The model is validated at 250 m spatial resolution and is parameterized to map two six-year epochs: 2009–2014 (Epoch 1) and 2019–2024 (Epoch 2). Utilizing multi-year epochs assists in characterizing a baseline of weather patterns and interannual climate, aiding the evaluation of presence probability over time. The 250 m spatial resolution is moderately fine for species distribution modeling at the Arkansas scale and can reveal dynamic patterns when paired with fine-scale temporal aggregation selections.

The Random Forest Species Distribution Model (RFSDM) utilizes nine predictor variables along with specimen samples from Dowling et al. (2022) (Williams et al., *Preprint*). Temperature, NDVI, and Standard Precipitation Index (SPI) were highly valued variables in simple Mean Decrease Impurity (MDI) testing, while Gross Primary Production (GPP) and Evapotranspiration (ET) were highly valued variables in Permutation Importance (Williams et al., *Preprint)*. The RFSDM’s overarching finding was an overall 13.1% rise in probabilistic tick habitat suitability across Epochs 1 and 2 for the selected June and July peak sampling period.

### 1.3 Modifiable Temporal Unit Problem

The Modifiable Temporal Unit Problem (MTUP) describes a known challenge relating to temporal aggregation that can introduce bias and impact the validity or generalizability of model findings (Çöltekin et al., 2011; Jelinski & Wu, 1996). Whether purposeful decisions are made to bias results or accidental bias occurs as a result of disregarding temporal aggregation selection, MTUP is a persistent problem that is not frequently discussed in ecological or public health contexts (H. Y. Wan, 2025). Fundamental questions such as what months or years to use to train a model, how to handle temporal misalignment of *in situ* data and remote sensing imagery, or what temporal ranges to use to determine a timeseries trend are examples of MTUP. Temporal decisions are rarely arbitrary, but even when temporal selections are strongly justified, MTUP is still a potential source of bias and can lead to drastically different characterizations, ecological policy, and directions for future research.

### 1.4 Objectives

This research effort addresses two primary objectives. (*1*) To explore the MTUP as it relates to species distribution modeling by comparing numerous temporal ranges across epochs and the different implications for ecology and public health. (*2*) To leverage known challenges of the MTUP and further explore spatiotemporal tick habitat suitability to better inform public health stakeholders and the Arkansas public about TBD risk across time scales.

## 2 Materials and Methods

### 2.1 Study Area and Species Distribution Mapping

Arkansas is located in the South Central United States; the landscape is comprised of 57% forest cover, and is advantageous for ticks and their hosts, aside from the eastern portion of the state, which is largely made up of cropland, much of which is frequently irrigated or purposefully flooded for rice production (Dewitz, 2023; Mahbub et al., 2025; Williams et al., *Preprint)*. The RFSDM was utilized to classify habitat suitability across Arkansas from 2009– 2024. Outputs were generated with different temporal perspectives, such as monthly outputs, quarterly seasons, and full-year aggregations. Each time range is then compared across epochs by subtracting Epoch 1 results from Epoch 2. The seasonal aggregations are scientifically enlightening but also allow for a culturally engaging manner of expressing habitat suitability variations with the Arkansan public. In the United States, seasonal distribution of ticks is a pinnacle conversation among the public and public health specialists (Wężyk et al., 2025), supporting the importance of reviewing seasonal temporal aggregations alongside finer aggregations like monthly ranges. For this study, each season is a composite of three months; Spring is a composite of March–May, Summer is a composite of June–August, Fall is a composite of September–November, and Winter is a composite of December–February, encompassing the first of each month through the final day of the final month in the timeframe.

### 2.2 Materials

Google Earth Engine (GEE) (Gorelick et al., 2017) was utilized to craft the RFSDM and export the GeoTIFF images. ArcGIS Pro, version 3.6 (ESRI, 2011) was utilized for cartographic visualization.

## 3 Results

The array of maps and associated histogram values depict drastic variations in classified habitat suitability in Epoch 1 and 2 depending on the temporal aggregation of choice. The various aggregations’ descriptive statistics are included in Table S1. In *Figure 3*, monthly aggregations and seasonal epoch aggregations each display important ecological areas of significance. For instance, May of Epoch 1 is shown to have the highest classified suitability of all months, across Epoch 1 and 2, but this classification is normalized by March of Epoch 1 in the Spring output (*Figure 1*). June and July maintained high classified suitability in the northwestern portion of Arkansas in Epoch 1, but suitability spatially decreased overall in these months as compared to May. *Figure 2* depicts the spatial continuation of high suitability across Arkansas through these vital summer months in Epoch 2.

**Figure 1:**
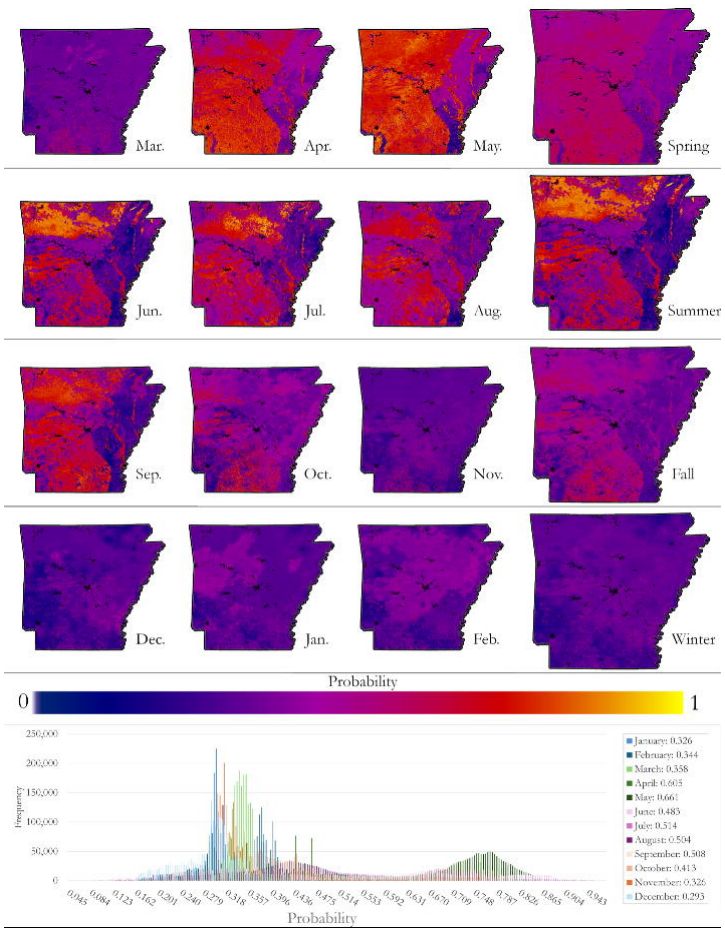
Full panel display of Species Distribution Maps from Epoch 1 per month, aggregated to seasons, with a histogram of classified values and specified mean values per month.

**Figure 2:**
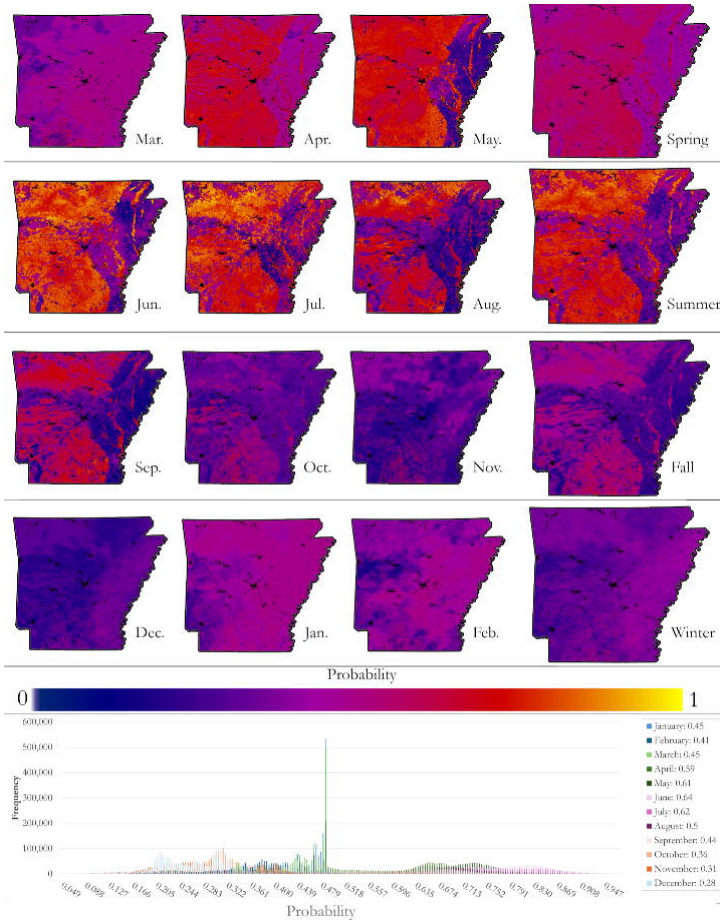
Full panel display of Species Distribution Maps from Epoch 2 per month, aggregated to seasons, with a histogram of classified values and specified mean values per month.

**Figure 3:**
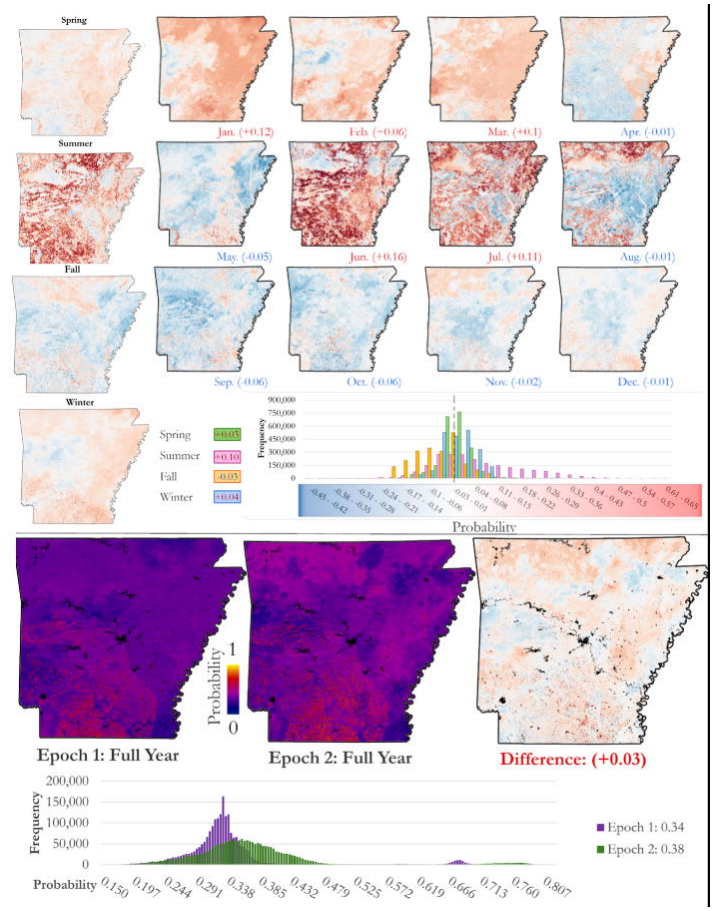
Maps detailing the proportional difference (+ or -) of classified species habitat suitability over seasons from Epoch 1 to Epoch 2, illuminating important spatiotemporal variability in tick distribution across seasons over time. Total probability change per temporal aggregation are listed below each output map.

*Figures 1 and 2* contain histograms of probability distribution per month. Values range from 0.28 in December of Epoch 2 to 0.66 in May of Epoch 1. *Figure 3* visualizes these variations per month, offering a spatiotemporally explicit manner of evaluating monthly shifting fundamental niche standards for ticks. Decreased probability was largely found in southern and western portions of the state, with increase probability coming from northern and eastern regions. Given the advantageous landscape of Arkansas, these variations are largely related to variations in climatic variables such as humidity, precipitation, and temperature, with corresponding impact on environmental variables such as vegetative indices.

*Figure 3* portrays each season’s overall aggregated variation in habitat suitability classification. All seasons saw increases in suitability over time aside from Fall, which only decreased by 3% overall. Summer months in Arkansas drastically rose in classified habitat suitability, from a 50% state level aggregated suitability in Epoch 1 compared to 59% in Epoch 2. Interestingly, in the histogram values from Epochs 1 and 2 as depicted by *Figures 1* and *2* respectively, summer months in Epoch 1 decreased spatially in classified suitability, leading to a bimodal distribution of high classified suitability in late spring (May), and separately increased presence probability in September. The spatial continuation of habitat suitability through summer months drastically increases the overall aggregated presence probability classification from Epoch 1 to Epoch 2, and is important to be addressed thoroughly, while also stressing the importance of finer temporal aggregations to fully understand the spatiotemporal variability of shifting ecological standards.

*Figure 3* contains a histogram that while paired with the accompanying above full-year aggregation maps across each six-year epoch displays a change of +0.03 proportional probability. The bimodal nature of Epoch 1 is smoothed into higher classified habitat suitability in Epoch 2, and despite having more months of decreased probability over time (April, May, August, September, October, November, and December), the decreases in probability were minor compared to increased probability in the remaining five months. The greatest increases in presence probability occurred in the northern portion of the state and across the central-southern regions, while decreases to overall classified suitability occurred in the central-western portion of the state near Oklahoma and Texas state borders. Fascinatingly, although the eastern portion of Arkansas is overall classified as lower habitat suitability than the remainder of the state in any given month, the region increased in presence probability over the study timeframe.

## 4 Discussion

By evaluating the RFSDM through specifically chosen temporal aggregation selections, the MTUP has been displayed. Each output offers different potential public health and ecological implications. Over-aggregation in the Epoch 1 and 2 full-year outputs displays a small amount of change that must be further explored at more granular temporally scales. Simultaneously, finer temporal selections exposed that more months per year slightly decreased in habitat suitability, which could easily be misunderstood as decreased overall probability of tick presence. The seasonal temporal aggregations of *Figure 3* serve the purpose of depicting variations in presence probability over time in a manner that is easily understandable by the public.

## 5 Conclusion

Fine scale spatiotemporal modeling of habitat suitability from 2009–2024 has been conducted and has illuminated dynamic variations in tick presence probability across months and seasons over time. Overarchingly, it is apparent that there are increases in suitability in January, February, March, June, and July. Decreases in habitat suitability are small compared to increases, leading to higher aggregated probability in Epoch 2 (2019–2024) than Epoch 1 (2009–2014).

Varying temporal selections expectedly impact presence probability, indicating the need for careful consideration of temporal aggregations when modeling habitat suitability. Variations in fundamental tick ecological niche conditions lead to spatiotemporally unique implications that require spatiotemporally unique visualization strategies.

Evaluating these implications in Arkansas serves two important purposes: (1) to understand how environmental forces impact tick habitat suitability over time in an endemic state as to illuminate public health and veterinary risks, and (2) to display the MTUP in context of a medically and socially important vector species. Temporal aggregation selections made while presenting ecological niche or species distribution models require careful thought to the intended function of the model and any potential bias that may impact results. Time is so important in defining ecological conditions, any suggestion of suitability requires explicit temporal consideration.

