## Supplemental Table for "A multi-temporal view of tick habitat suitability across Arkansas"

Table S1. Accompanying descriptive statistics.

| Temporal Aggregation | $\mu$ | $\sigma$ | Min | Max |
| --- | --- | --- | --- | --- |
| January – Epoch 1 | 0.33 | 0.05 | 0.17 | 0.67 |
| January – Epoch 2 | 0.45 | 0.06 | 0.21 | 0.78 |
| January – Difference | 0.12 | 0.07 | -0.33 | 0.52 |
| February – Epoch 1 | 0.34 | 0.06 | 0.15 | 0.77 |
| February – Epoch 2 | 0.41 | 0.08 | 0.15 | 0.80 |
| February – Difference | 0.06 | 0.08 | -0.46 | 0.58 |
| March – Epoch 1 | 0.36 | 0.06 | 0.16 | 0.76 |
| March – Epoch 2 | 0.46 | 0.07 | 0.20 | 0.79 |
| March – Difference | 0.10 | 0.06 | -0.47 | 0.52 |
| April – Epoch 1 | 0.61 | 0.16 | 0.18 | 0.90 |
| April – Epoch 2 | 0.59 | 0.10 | 0.26 | 0.83 |
| April – Difference | -0.01 | -0.40 | 0.09 | 0.50 |
| May – Epoch 1 | 0.66 | 0.17 | 0.07 | 0.96 |
| May – Epoch 2 | 0.61 | 0.19 | 0.10 | 0.95 |
| May – Difference | -0.05 | 0.10 | -0.60 | 0.71 |

| | | | | |
|---|---|---|---|---|
| June – Epoch 1 | 0.48 | 0.22 | 0.05 | 0.98 |
| June – Epoch 2 | 0.64 | 0.22 | 0.05 | 0.97 |
| June – Difference | 0.16 | 0.19 | -0.68 | 0.77 |
| July – Epoch 1 | 0.51 | 0.18 | 0.06 | 0.98 |
| July – Epoch 2 | 0.62 | 0.21 | 0.05 | 0.98 |
| July – Difference | 0.11 | 0.18 | -0.72 | 0.78 |
| August – Epoch 1 | 0.50 | 0.16 | 0.05 | 0.91 |
| August – Epoch 2 | 0.50 | 0.22 | 0.06 | 0.96 |
| August – Difference | -0.005 | 0.18 | -0.70 | 0.79 |
| September – Epoch 1 | 0.51 | 0.20 | 0.07 | 0.93 |
| September – Epoch 2 | 0.44 | 0.19 | 0.07 | 0.91 |
| September – Difference | -0.06 | 0.10 | -0.77 | 0.63 |
| October – Epoch 1 | 0.41 | 0.12 | 0.16 | 0.81 |
| October – Epoch 2 | 0.36 | 0.10 | 0.16 | 0.76 |
| October – Difference | -0.06 | 0.09 | -0.57 | 0.50 |
| November – Epoch 1 | 0.33 | 0.06 | 0.17 | 0.70 |
| November – Epoch 2 | 0.31 | 0.09 | 0.15 | 0.81 |

| | | | | |
|---|---|---|---|---|
| November – Difference | -0.02 | 0.08 | -0.49 | 0.51 |
| December – Epoch 1 | 0.29 | 0.06 | 0.15 | 0.72 |
| December – Epoch 2 | 0.28 | 0.07 | 0.15 | 0.71 |
| December – Difference | -0.01 | 0.06 | -0.44 | 0.49 |
| Spring – Epoch 1 | 0.54 | 0.11 | 0.21 | 0.83 |
| Spring – Epoch 2 | 0.55 | 0.09 | 0.32 | 0.81 |
| Spring – Difference | 0.01 | 0.05 | -0.29 | 0.40 |
| Summer – Epoch 1 | 0.50 | 0.16 | 0.11 | 0.90 |
| Summer – Epoch 2 | 0.59 | 0.19 | 0.10 | 0.94 |
| Summer – Difference | 0.09 | 0.13 | -0.49 | 0.67 |
| Fall – Epoch 1 | 0.42 | 0.10 | 0.18 | 0.77 |
| Fall – Epoch 2 | 0.37 | 0.10 | 0.15 | 0.73 |
| Fall – Difference | -0.04 | 0.06 | -0.42 | 0.45 |
| Winter – Epoch 1 | 0.33 | 0.05 | 0.17 | 0.72 |
| Winter – Epoch 2 | 0.38 | 0.06 | 0.21 | 0.76 |
| Winter – Difference | 0.06 | 0.05 | -0.36 | 0.47 |
| Full Year – Epoch 1 | 0.45 | 0.08 | 0.23 | 0.73 |

| | | | | |
|---|---|---|---|---|
| Full Year – Epoch 2 | 0.47 | 0.09 | 0.26 | 0.75 |
| Full Year – Difference | 0.03 | 0.05 | -0.25 | 0.37 |
